# Cellulose Magnetic Beads purification for cellular glycome analysis

**DOI:** 10.64898/2026.12.13.773722

**Authors:** Ryosuke Nagatomo, Matej Nemcic, Ken Hanzawa, Wei-Ze Kong, Clément Delannoy, Hiroto Hirayama, Misa Yasuda, Morihisa Fujita, Kazuki Nakajima, Yann Guérardel

**Affiliations:** Institute for Glyco-Core Research (iGCORE), Gifu University, 1-1 Yanagido, Gifu 501-1193, Japan; The United Graduate School of Agricultural Science, Gifu University, 1-1 Yanagido, Gifu 501-1193, Japan; CNRS, UMR 8576-UGSF-Unité de Glycobiologie Structurale et Fonctionnelle, Université de Lille, Lille, France; GlycoMIRAI, CNRS, IRL 2045, Nagoya University, Nagoya, Japan

**Keywords:** Glycomics, Purification, Cellulose Magnetic Beads, LC-MS

## Abstract

Cellulose magnetic beads (CMBs) offer a robust and cost-effective solution for simplifying glycan analysis by enabling efficient purification of fluorescently labeled glycans prior to LC-MS. Current workflows are constrained by purification steps that often incompletely remove excess derivatization reagents, compromising analysis. Here we demonstrate that CMBs significantly outperform hydrophilic interaction liquid chromatography solid-phase extraction (HILIC-SPE), achieving a 2000-fold reduction in residual procainamide (vs. 400-fold for SPE) while maintaining 90–99% recovery yields for *N*-glycans from diverse sources including IgG, serum, and cell cultures. We developed an automated 96-well plate-compatible system processing samples with performance matching manual protocols. Critically, this methodology extends beyond *N*-glycans to comprehensive cellular glycome profiling, including *O*-glycans and glycosphingolipid-derived glycans. Applied to HEK 293 and SLC35A1-knockout cells, we identified 50 distinct glycosphingolipids and established complete glycomic profiles, revealing significant glycosylation differences between wild-type and transporter-deficient cells. CMBs provide a versatile, high-throughput, and economical alternative for integrated multi-class glycan analysis from complex biological matrices, addressing a major bottleneck in glycoscience research.

## INTRODUCTION

Glycans are extracted and analysed from a diverse array of biological sources, ranging from purified glycoconjugates—such as pharmaceutical-grade glycoproteins—to complex matrices like body fluids (e.g., serum, urine, or saliva) for diagnostic or prognostic purposes, as well as cells and tissues. The choice of glycan release and analysis methods depends not only on the biological source but also on the study’s objectives and the analytical capabilities of the laboratory.

Glycan release typically combines chemical and enzymatic approaches, tailored to the specific linkage between the glycan and its aglycon moiety, which may include peptides, proteins, lipids (e.g., ceramides, phospholipids), or other natural molecules. However, the limited availability of enzymes capable of efficiently and reproducibly releasing glycans has constrained the development of automated, high-throughput, and reliable analytical methods. For instance, the widespread use of peptide-N4-(N-acetyl-β-glucosaminyl)asparagine amidases (PNGase F and A) has biased glycoscience research toward the study of asparagine-linked *N*-glycans, often at the expense of other glycan types, such as mucin-type *O*-glycans, *C*-linked glycans, and glycosphingolipids. This bias is reflected in structural databases: GlyTouCan, for example, references 22,667 *N*-glycans compared to only 4,711 *O*-glycans and 3,4285 ceramide-linked glycans. Similarly, endoglycoceramidases (EGCases), which cleave the glycosidic linkage between oligosaccharides and ceramides, have facilitated the analysis of glycosphingolipids (GSL) by generating intact oligosaccharides, though these require prior extraction and purification^1,2^.

Beyond enzymatic digestion, glycan processing often involves detergent– or solvent-based extraction for glycoproteins and glycolipids, respectively, as well as chemical release methods for glycans resistant to enzymatic cleavage. The release of mucin-type *O*-glycans from glycoproteins is particularly challenging. The most accessible enzyme, endo-α-*N*-acetylgalactosaminidase (*O*-glycanase), exhibits narrow substrate specificity, primarily targeting Galβ1-3GalNAcα1-Ser/Thr. While recent discoveries of *O*-glycanases with broader substrate specificities offer promising avenues for easier *O*-glycan release and analysis^3^, several chemical methods—such as reductive β-elimination, non-reductive β-elimination, and oxidative release—have been developed. Reductive β-elimination, though widely used for its high yield, results in the loss of the reducing end, precluding subsequent fluorescent tagging^4^.

Fluorescent labelling of the terminal reducing end is among the most popular and versatile approaches for glycan analysis, as it partially combines the advantages of permethylation— such as increased sensitivity, access to structural details, and orthogonal purification—with the ease of handling native glycans. For quantitative glycan analysis, liberated glycans are typically tagged with fluorescent labels, including anthranilic acid, 2-aminobenzamide (2-AB), procainamide (ProA), or the quinoline fluorophore RapiFluor-MS (RFMS). Extensive comparisons of fluorescent probes for glycan analysis, particularly *N*-glycans, have been conducted using LC/MS, highlighting their distinct advantages and limitations^5–7^. While 2-AB and 2-aminobenzoic acid (2-AA) remain standard choices for positive and negative mode mass spectrometry, respectively, newer alternatives like ProA and RFMS have demonstrated superior performance in specific contexts. ProA, for example, offers significantly enhanced MS ionization efficiency and chromatographic resolution compared to 2-AB, with up to 15-fold higher MS signal intensities and improved detection of minor glycan species, including sialylated structures^6,8^. Its lower cost also makes it a practical choice for academic research compared to RFMS.

Purification is a critical step in glycomics and glycoproteomics, enabling accurate structural characterization and quantitative analysis. Traditional methods include gel filtration chromatography, solvent precipitation, and solid-phase extraction (SPE), primarily based on hydrophilic interaction and reverse-phase chromatography. Hydrophilic Interaction Liquid Chromatography (HILIC) SPE is nowadays the reference cleanup method for labelled glycans, although it often fails to completely remove excess label reagent used in massive molar excess during the labelling procedure. Cellulose-based chromatography has emerged as a powerful tool for isolating glycans and glycopeptides from complex biological mixtures, leveraging hydrophilic interactions to selectively retain glycans while removing impurities such as salts, peptides, and excess derivatization reagents. Early work demonstrated the use of cellulose for glycopeptide enrichment^9^, while the development of cellulose-based hydrophilic interaction liquid chromatography (HILIC) columns enabled selective isolation of both glycopeptides and glycans. Ruhaak et al. introduced a HILIC-based high-throughput sample preparation method for *N*-glycan analysis^10^, and Selman et al. developed cotton HILIC SPE microtips for microscale purification^11^. Systematic comparisons of SPE materials identified microcrystalline cellulose (MCC) as the most effective, with recovery rates exceeding 70% (Zhang et al. 2014). A significant advancement was achieved by Han et al., who introduced absorbent cotton HILIC columns for the purification of *N*– and *O*-glycans and their derivatives, achieving an average glycan recovery of 91.7% and a binding capacity of 9 mg/g of maltohexaose^12^. Most recently, cellulose-functionalized magnetic beads (CMBs) were successfully introduced for high-throughput purification of fluorescently derivatized *N*-glycans, demonstrating compatibility with multiple labels (ProA, 2-AB, RFMS) and validation using human serum IgG, bovine fetuin, and recombinant alpha-1-antitrypsin^13^. Using, low cost commercially available cellulose magnetic particles that have been developed for automated nucleic acid purification^14,15^, our laboratory has recently developed an automated procedure for the glycoproteomic analysis of clinical serum and tissue samples, showcasing its possible use for complex biological media^16^. Thus, the robustness, cost-effectiveness, and automation compatibility of CMBs make them particularly suitable for high-throughput glycan profiling in biopharmaceutical development and quality control.

Currently, glycomics analyses of complete organisms, tissues, or cells are typically restricted to one type of glycan due to the specific approaches required for each. Some studies combine the analysis of *N*– and *O*-glycans to obtain a more comprehensive landscape of cell surface glyco-epitopes^17–20^. However, few studies have embraced the integrated analysis of *N*-glycans, *O*-glycans, and glycosphingolipids^21^, despite the publication of several integrated methodological approaches in recent years^22,23^.

In this study, we summarize and extend previous work on the purification of derivatized glycans by demonstrating that CMBs can be advantageously used to purify *N*-glycans, *O*-glycans, and glycosphingolipids isolated not only from purified molecules but also to efficiently and rapidly establish total glycomics profiles from cell cultures.

## MATERIAL AND METHODS

### Reagents

All reagents used in this study were sourced from commercial suppliers. Triton X-100 and Procainamide·HCl were obtained from KANTO CHEMICAL. Dithiothreitol, Iodoacetamide, Acetonitrile (ACN), 2-Propanol, Chloroform, Trifluoroacetic acid, Methanol, 1,8-Diazabicyclo[5.4.0]undec-7-ene, Dimethyl sulfoxide, Acetic acid, Ammonia Solution (28%) and Formic acid were purchased from FUJIFILM Wako Pure Chemical. Trichloroacetic acid, Trypsin from Porcine Pancreas, and Sodium cyanoborohydride were acquired from TOKYO CHEMICAL INDUSTRY. Sep-Pak Vac 3cc (500 mg) was supplied by Waters. PBS was supplied by Nissui. PNGase F (500,000 U/mL), 10X GlycoBuffer 2, Glycoprotein Denaturing Buffer, 10% NP-40, Endoglycoceramidase I, and EGCase I Reaction Buffer were supplied by NEW ENGLAND BioLabs. Hydroxylamine solution (50% wt.% in H₂O) was supplied by SIGMA. ReliaPrep™ Resin was supplied by Promega.

### Release of *N-*glycans from IgG and serum

*N*-glycans were released from IgG and serum by PNGase F according to manufacturer’s protocol (New Engand Biololabs, Ipswich, USA).

### Cell culture

HEK293 and SLC35A1-KO cells were maintained in high-glucose Dulbecco’s modified Eagle’s medium (DMEM) supplemented with 10% FBS^24^. All cells were cultured at 37°C in humidified air containing 5% CO_2_ until they reached approximately 90% confluency in 10-cm dishes. The culture medium was then aspirated, and the cells were gently washed three times with 5 mL of ice-cold PBS. Cells were harvested with 5 mL of ice-cold PBS by pipetting and collected into a 15 mL tube. The dish was subsequently rinsed with an additional 2 mL of ice-cold PBS, which was collected in the same 15 ml tube. The cell suspension was centrifuged at 800 x*g* for 4 min, and the cell pellets were used for glycan sample preparation.

### Sequential extraction of glycoproteins and glycolipids from cells

Glycosphingolipids, *N*-glycans and *O*-glycans were sequentially released according to previous procedure, with adaptations^21,25^. In brief, cell pellets were gently resuspended in 1 mL of ice-cold PBS, transferred to a 1.5 mL tube, centrifuged at 800xg for 3 min, and the supernatant was removed. This washing step was repeated four times. The cells pellets were sequentially extracted three times by chloroform/methanol (2:1, v/v) and chloroform/methanol (1:2, v/v) with intermediate centrifugations. Pellets contained glycoproteins whereas supernatant contained glycolipids. Glycolipid fraction was de-O-acylated with 0.1 M NaOH in chloroform/methanol (1:1, v/v) at 37 °C, 2 h and purified on a C18 Sep-Pak cartridge (Waters). Cartridge was washed with methanol/water (1:1, v/v) and eluted successively by methanol, chloroform/methanol (1:1, v/v) and (2:1, v/v). Pooled eluates were dried under a nitrogen flux. Purified glycolipids were then digested by 20 mU (20 μL) of Endoglycoceramidase II from Rhodococcus sp. (Sigma) in 80 μL of 50 mM aqueous sodium acetate with 0.1% of sodium taurodeoxycholate (Sigma) at pH 5 at 37°C for 72 h.

Protein pellets were suspended in 1 mL of PBS containing 1% of triton X-100 and sonicated for 2 min in an ice bath. The mixture was stirred at 37 °C overnight. After centrifugation at 13,000 rpm for 10 min at room temperature, proteins and glycoproteins contained in supernatants were reduced with 100 μL of a 0.1 M DTT in PBS solution at 37 °C for 1 h under stirring and then alkylated by adding 110 μL of a 0.5 M iodoacetamide in PBS solution and incubated at 37 °C for 1 h under stirring. Proteins and glycoproteins were precipitated by adding 130 μL of a saturated trichloroacetic acid solution and placed at −20 °C for 30 min. After centrifugation at 13,000 rpm for 10 min at 4 °C, the pellet was washed 3 times using 1 mL of cold acetone (−20 °C). After drying with a vacuum Speed Vac (Eppendorf, Hamburg, Germany) (5 min.), 500 μL of a 50 mM NH4HCO3 solution was added, followed by 40 μL of a 2 mgmL−1 trypsin in a 50 mM NH4HCO3 solution and then incubated at 37 °C for overnight. Contaminating glycogen fragments were removed using a C18 SPE cartridge equilibrated in a 5% acetic acid solution (10 mL). Peptides and glycopeptides were recovered by successively passing 10 mL of 20%, 40% and 60% 2-propanol in 5% acetic acid. After vacuum drying, they were resuspended in 500 μL of a 50 mM NH_4_HCO_3_ solution, and 1 μL of a PNGase F (62,5 IU) was added to release *N*-glycans (37°C, overnight), which were recovered in the unretained fraction of a C18 SPE cartridge operated as previously. Remaining O-glycopeptides were recovered by pooling the 3 different isopropanol fractions (20, 40 and 60%), and freeze-dried before chemical release of *O*-glycans by a non-reductive β-elimination procedure as previously developed^4,26^. In brief, dry glycopeptide samples were incubated in 200 μL of a 20% hydroxylamine, 40% 1,8-diazabicyclo[5.4.0]undec-7-ene (DBU) solution in water and incubated 2h at 37°C. 800 μL of cold acetone. 4 mL of acetonitrile was added and the solution applied to a Discovery DPA-6S HILIC SPE, (100 mg of bulk material (Sigma-Aldrich, Saint-Louis, USA) packed in a Poly-Prep column (Bio-Rad, Richmond, CA, USA)). The column was washed with 4mL acetonitrile and eluted with 3.5 mL of 0,5% of acetic acid in 20% acetonitrile and dried.

### Procainamide labelling and purification

Procainamide labelling of glycans (NG, OG, LG) was done according to originally reported procedure^8^. In brief the samples were dried with a SpeedVac prior to labelling and labelled with 400 mM procainamide prepared in DMSO/acetic acid (7:3 v/v) and 1 M sodium cyanoborohydride under a laboratory fume hood. The reaction mixture was heated at 65◦C for 3 h before purification by either HILIC-SPE of CMB. For HILIC-SPE, cartridges Discovery DPA-6S SPE, 50 mg/1 mL (Sigma-Aldrich, Saint-Louis, USA) were washed with 200 µL of ethanol/water (70:30) and 200 µL of water, followed by equilibration with 1 mL of acetonitrile/water (96:4). Sample was loaded on the column and washed five times with 200 µL of acetonitrile/water (96:4). The labelled glycans were eluted with 180 µL of water and dried. For CMB purification, a 20 µL aliquot of magnetic beads solution (ReliaPrep^TM^ Resin, Promega, Madison, USA, 50 mg/mL) was placed on a magnetic rack to remove the solvent. The beads were then washed sequentially with 1000 µL of ultrapure water and 1000 µL of acetonitrile, with vortexing and solvent removal after each wash. Finally, 960 µL of acetonitrile was added to the beads. For purification, 960 µL of the prepared magnetic beads solution was mixed with 40 µL of the ProA-labelled glycan reaction solution and vortexed. The mixture was shaken at 1500 rpm for 30 minutes, placed on a magnetic rack, and the solvent was removed. The beads underwent two washes with 1000 µL of ACN:water (95:5, v/v), each involving shaking at 1000 rpm for 5 minutes, magnetic separation, and solvent removal. Elution was performed by adding 300 µL of ultrapure water, shaking at 1500 rpm for 10 minutes, and centrifuging at 13,000 rpm for 2 minutes. The tubes were set on a magnetic rack and the supernatant was collected and dried using a centrifugal vacuum concentrator. The purified labelled *N*-glycans were re-suspended in 100 µL of ACN:water (75:25, v/v) before LC-FLR-MS analysis.

### LC-FLR-MS/MS conditions

ProA-labelled glycans were separated at 60 °C on a XBridge Glycan BEH Amide column (2.5 μm, 2.1 mm×150 mm, Waters) fitted on a ACQUITY UPLC I CLASS PLUS (Waters). Acetonitrile and 50 mM ammonium formate (NH₄HCO₂) were used as eluting solvents with the following ACN/NH₄HCO₂ gradient: 0.0 min., 25:75; 40.0 min., 60:40; 42.5 min, 20:80; 47.5 min, 20:80; 50.0 min., 75:25; 60.0 min., 75:25. Glycans were detected using an online fluorescence detector (λ_ex_ = 310 nm, λ_em_ = 370 nm) coupled to a SYNAPT-XS mass spectrometer (Waters) operated in positive electrospray ionization mode. The capillary voltage was set to 1.0 kV, the source temperature to 150 °C, and the desolvation temperature to 400 °C. Full MS spectra were acquired in sensitivity mode over an m/z range of 500–2000. Data-dependent acquisition (DDA) was performed by selecting the five most intense precursor ions for collision-induced dissociation (CID) MS/MS analysis, with MS/MS spectra acquired over an m/z range of 100–2000. Dynamic peak exclusion feature was set to enabled (10 seconds). Low-mass collision energy (LM CE) ramp start/end values were set to 20 V, while high-mass collision energy (HM CE) ramp start/end values were set to 60 V. LockSpray was operated using leucine enkephalin (m/z 556.2771) as the lock mass reference, with the following acquisition settings: scan time, 0.2 s; scan interval, 30 s; scans to average, 3; mass window, ±0.25 Da.

### LC-FLR conditions

HPLC was performed with Nexera HPLC system (Shimadzu) coupled with RF-20A fluorescent detector (Shimadzu). ProA-labelled glycans were separated at 40 °C on a XBridge Glycan BEH Amide column (2.5 μm, 3.0 mm×150 mm, Waters). Acetonitrile and 50 mM ammonium formate (NH₄HCO₂) were used as eluting solvents with the following ACN/NH₄HCO₂ gradient: 0.0 min., 70:30; 30.0 min., 50:50; 32.5 min, 30:70; 37.5 min, 30:70; 38.0 min., 70:30; 45.0 min., 70:30. Glycans were detected using an online fluorescence detector (λ_ex_ = 310 nm, λ_em_ = 370 nm).

## RESULTS AND DISCUSSION

### Cellulose magnetic beads efficiently purify procainamide-labelled *N*-glycans from multiple sources

First, we investigated the added value of using CBM to purify glycans isolated from simple or complex mixtures, in order to evaluate the potential influence of the glycoconjugates’ complex molecular environment. To achieve this, we labelled glycans isolated from increasingly complex molecular environments, including commercial dextran oligomers, *N*-glycans released from commercial IgG, human serum and human cell culture, using procainamide (Fig. 1a). We then purified them using reference protocols and analysed them using LC-FLR-MS/MS, as described in the Materials section.

**Figure 1.**
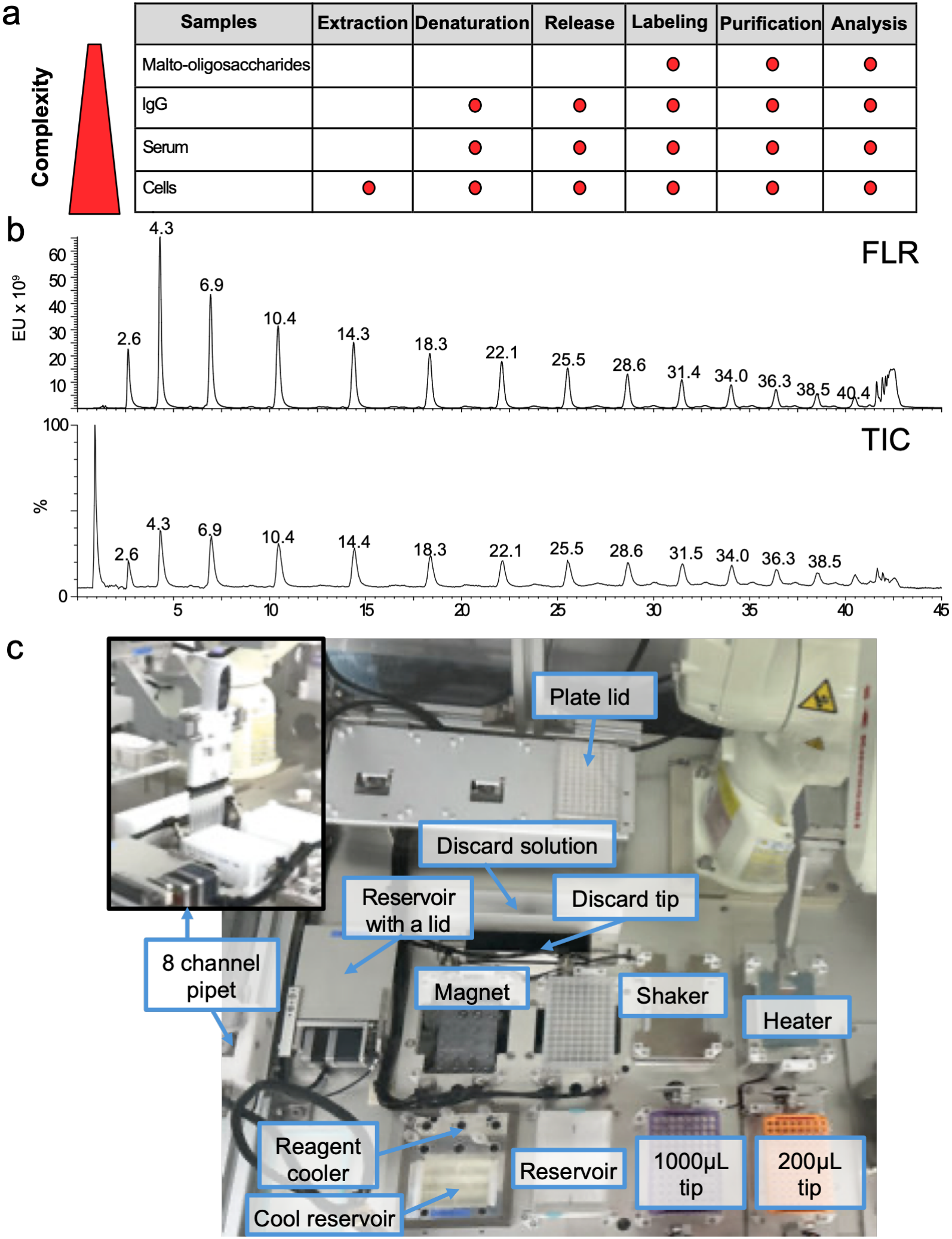
– (a) Summary of the processing steps for all samples used to showcase the use of CMB in the present report. (b) LC-FLR-MS analysis of CMB purified dextran oligomers labelled with ProA: fluorescent (FLR) and Total Ion Current (TIC) chromatograms of CMB purified ProA-oligomers. (c) Arrangement of the automated-preparation system.

To verify the reliability of the method, we compared ProA-labelled glycans originating from different sources, which were purified using CBM, with those that were not purified and those that were purified using HILIC SPE. We then analysed them using LC-FLR-MS/MS. Furthermore, to demonstrate the utility of this method, we extended our study to analyse full glycomes, including *N*-glycans, *O*-glycans, and glycosphingolipids, and showed that it is possible to easily compare the glycosylation capacities of wild-type (WT) cells and cells deficient in the synthesis of the CMP-sialic acid transporter SLC35A1.

As shown in Figure 1b, CMB purification is well suited to the purification of oligosaccharides following labelling with ProA, as shown using commercial malto-oligosaccharides. The one-pot purification procedure produces extremely clean LC-FLR-MS chromatograms with minimal background noise and no remaining ProA, as can be seen on both the total ion current and the fluorescence chromatograms.

Furthermore, we have developed an automated labelling and purification system for procaine-amide-labelled glycans (Fig. 1c). This system is compatible with various 96-well plates and uses an eight-channel pipette to dispense samples of 10–1,200 µl. The thermostatic heater can maintain a temperature of 65 °C for labelling. Following ProA labelling, CMB, a reagent cooler and acetonitrile were added to each sample in the reservoir. The ProA-labelled glycans can then be further purified using CBM on the magnet. We evaluated the robot platform against the established manual procedure in terms of the intensity obtained. The recovery and cleaning efficacy of automated CBM purification of ProA-labelled isomalto-oligosaccharides was almost the same as manual operation (Fig. S1).

Similarly, the efficiency of purification of labelled *N*-glycans isolated either from commercial IgG or from Human serum and the quality of LC-MS analysis of resulting *N*-glycans in different conditions were assessed. As shown in Figure S2, FLR chromatograms of both *N*-glycan samples showed a strong reduction in the intensity of the early eluting non-glycan signals following SPE and CMB purifications as compared to no purification. Quantification of the remaining free ProA fluorescence intensity in the non-retained signals at RT 0.8-5 min showed an average 400 fold decrease after SPE and 2000 fold decrease after CMB as compared to non-purified *N*-glycans, demonstrating the efficiency of CBM purification (Fig. S2). The quantification of fluorescence signals associated to identified *N*-glycan signals established that about 90 % and 99 % of glycans isolated from IgG and serum, respectively, were recovered after purification by CMB whereas the recovery yield was only 38 % and 88 % after SPE. The combination of recovery yield and cleaning efficacy allowed us to evaluate that the *N*-glycan signal over remaining fluorescent probe was 2.0:1 after CMB and 0.3:1 after SPE for IgG and was 9.3:1 after CMB and 0.47:1 after SPE.

The signal to noise computed from total signal regions (RT 12 to 25 min.) and chromatogram regions (RT 3 to 12 min.) from FLR chromatograms of IgG and serum derived *N*-glycans expressed as Peak to Peak values showed a dramatic increase for both IgG (x14,2 and x8,0) and serum samples (x7,5 and x 6,2) following CMB as compared to HILIC-SPE and non-purified sample, which demonstrates the added value of CMB compared to HILIC-SPE (Fig. S3).

Following CMB purification, individual *N*-glycans from each sample were identified owing to their retention times compared with standard molecules and literature, to the *m/z* values of their parent ions and to their MS/MS profiles (Fig. 2). Doing so, we have identified twenty major *N*-glycans in commercial IgG sample and nineteen from the serum sample. IgG was exclusively composed of complex type *N*-glycans, ranging from truncated biantennary GlcNAc_2_Man_3_GlcNAc_2_ to trisialylated triantennary *N*-glycans, with a majority of core fucosylated core, in perfect agreement with previous studies^5–7^. Similarly to IgG, serum *N*-glycome contained a combination of complex neutral and sialylated *N*-glycans up to a tri-antennary, tri-sialylated *N*-glycan but was dominated by a single non-core fucosylated, biantennary, di-sialylated *N*-glycan. In contrast to IgG, serum also contained oligomannosylated *N*-glycans ranging from the Man5 to Man9. Again, this profile is in perfect agreement with previous reports^27^.

**Figure 2.**
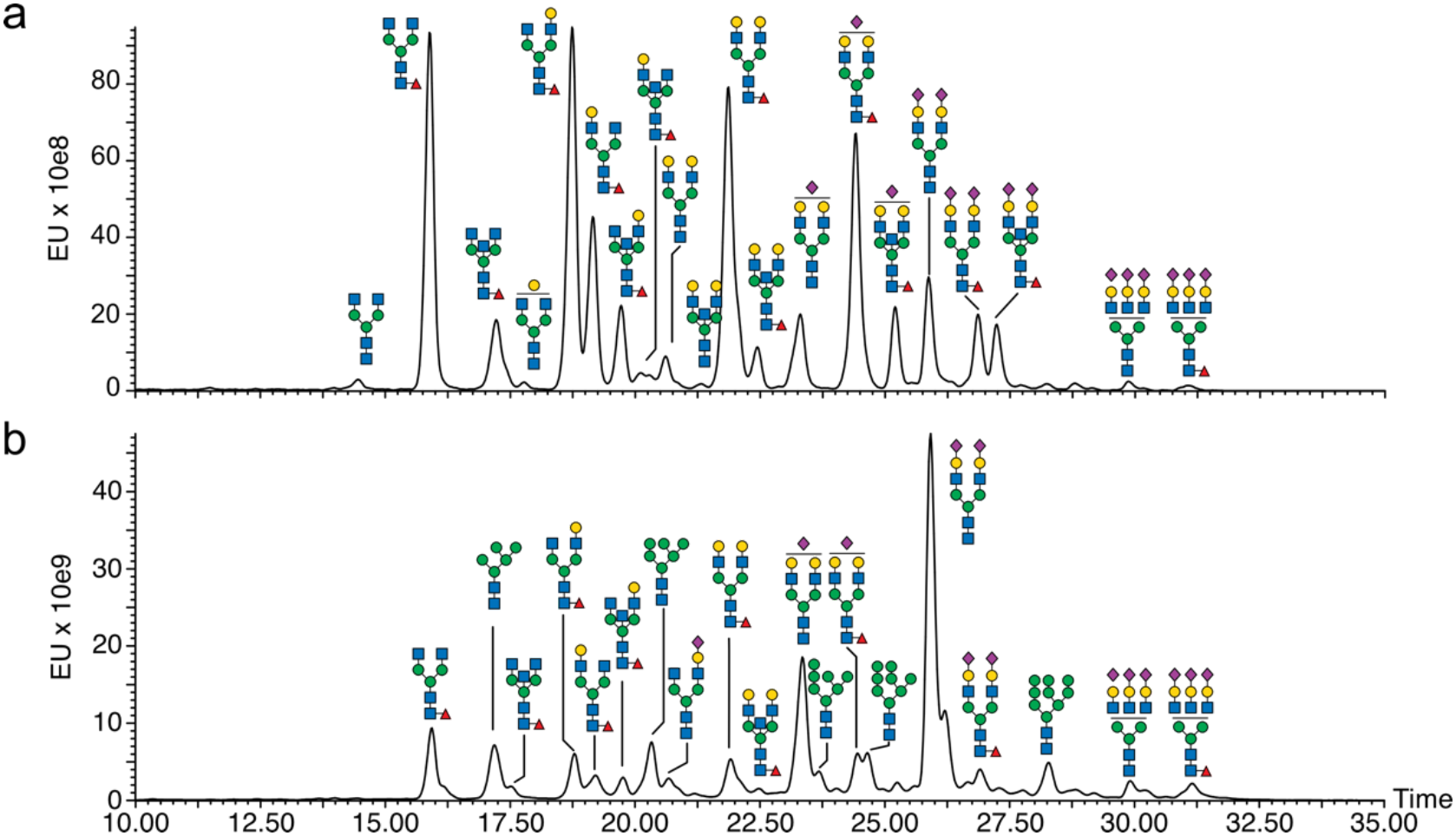
– Analysis of CMB-purified, ProA-labeled *N*-glycans isolated from (a) commercial IgG and (b) Human serum. FLR chromatograms from RT 10 to 35 min. are shown with *N*-glycans identified based on their *m/z* values, MS/MS fragmentation patterns, in comparison with in-house and published data. The oligosaccharide structures were drawn according to SFNG nomenclature as follows: blue square, GlcNAc; green circle, Man; yellow circle, Gal; red triangle, Fuc; purple diamonds, Neu5Ac^28^.

Altogether, comparison of purification methodologies and analysis of ProA-labelled *N*-glycans by LC-MS/MS demonstrated that CMB could efficiently purify glycan and deliver high-quality analyses from both purified IgG, but also total serum samples.

### Comparison of the total glycomes of HEK 293 and SLC35A1-KO cells

Following the demonstration that CBM could advantageously be used to purify ProA-labelled *N*-glycans from a variety of biological material, we intended to evaluate the possibility of analysing extended glycome that includes *N*-glycans, mucin-type *O*-glycans and glycosphingolipids from cell cultures using the same methodology. To do that, total glycolipids were sequentially extracted from a single batch of cultured cells first by solvent extractions using mixtures of chloroform, methanol and water and then by detergent solubilization of total proteins and glycoproteins from remaining cell pellets, as described in the materials section (Fig. 3). Organic fractions were pooled, dried and alkali-sensitive lipids were degraded by mild saponification before purification of mild alkali-resistant glycosphingolipids by reverse phase SPE. Then, glycosphingolipids were treated with Endoglycoceramidase (EGCase) to separate the ceramide part and the glycan moiety from the GSL (L-glycans). The glycoproteins solubilized in a triton-containing buffer were reduced, alkylated and proteolyzed by trypsin digestion. Then, *N*-glycans and *O*-glycans were sequentially released from glycopeptides by PNGase F digestion and non-reductive β-elimination using an organic superbase, 1,8-diazabicyclo[5.4.0]undec-7-ene (DBU) as recently described^4^, respectively. This procedure allows to generate reduced N, O– and L-glycans that can be equally substituted by ProA and submitted to LC-FLR-MS/MS analysis. To showcase the usefulness of CMB to establish full glycomes, we have used HEK 293 cell line as a model. HEK 293 are widely used in biological sciences because they grow robustly in culture, are highly amenable to transfection, and serve as a versatile platform for recombinant glycoprotein production, viral vector generation, receptor signalling studies, ion-channel work, and gene-expression assays^29^.

**Figure 3.**
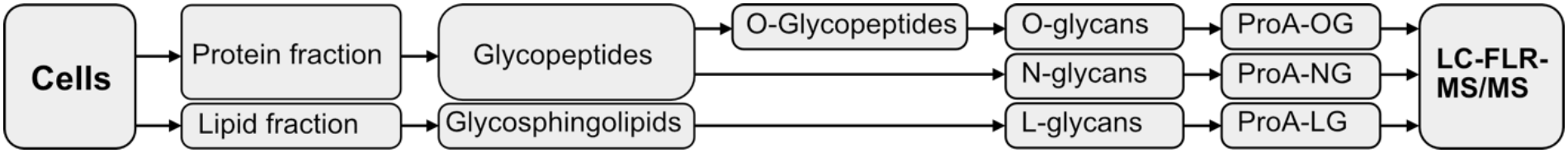
– Sequential extraction procedure used for extracting and analysis glycoprotein-linked glycans (NG and OG) and glycolipids linked glycans (LG)

### Analysis of cellular glycosphingolipids

LC-FLR-MS/MS analysis of ProA-LG allowed to identify 50 different GSLs from Human derived HEK 293 cells, based on the RT, *m/z* value and MS/MS patterns of individual signals using manual identification, supported by the newly developed GlycoMsHelper R package^30^ (Table 1a and 1b, Fig. 4a). The proposed structures were then asserted based on the known biosynthetic pathway of Human GSLs and MS/MS fragmentation patterns, as shown below^31^. The presence of all GSLs was manually confirmed only when total or partial MS/MS pattern was available, which tends to under evaluate the number of potential GSLs but increase the solidity of their assignment. Out of the 50 GSL, 22 were shown to be sialylated, with one or two sialic acids residues, and the remaining 28 neutral. The vast majority of sialylated ProA-LG were substituted by Neu5Ac, as one would expect from a Human cell line but two minor signals at *m/z* 1072,5 and 1234,5 were conclusively identified as isomers of GM2 (GM2Gc, **LG8**) and GM1b (GM1bGc, **LG18**) substituted by a residue of Neu5Gc. These minor compounds are believed to result either from the transfer of Neu5Gc, which is present in the serum, onto GSL substrates, or from their presence in the serum itself. However, it is not possible to discriminate between these two hypotheses here. Out of the 20 observed Neu5Ac-containing ProA-LG, 7 were identified as gangliosides and 12 as belonging to lacto-series GSL based on their *m/z* values and their MS/MS patterns (Fig. 5, 6). Gangliosides contained GM1, GM2, GM1 and GD1. Three isomers of GM1, GM1a (**LG9**), GM1b (**LG11**) and the more rarely identified GM1α (**LG16**) could be distinguished based on different RT and characteristic MS/MS patterns. Similarly, two isomers of GD1, GD1a (**LG15**) and GD1b (**LG21**) could be distinguished. All the other identified sialylated GSL contained elongated sequences made of from 2 to 4 LacNAc sequences that were substituted by 1 or 2 Neu5Ac and up to 2 fucose residues. They were thus identified as isomers of nLc6S, nLc8S, nLc8FS, nLc8S2, nLc8F2S, nLc10S and nLc10FS. Finally, the remaining 28 non sialylated GSL were identified as belonging to globo-series (Gb3, Gb4n) and (neo)lacto-series between nLc4 and nLc10 substituted by up to 6 residues of fucose for the largest one observed at *m/z* 2534,5.

**Figure 4.**
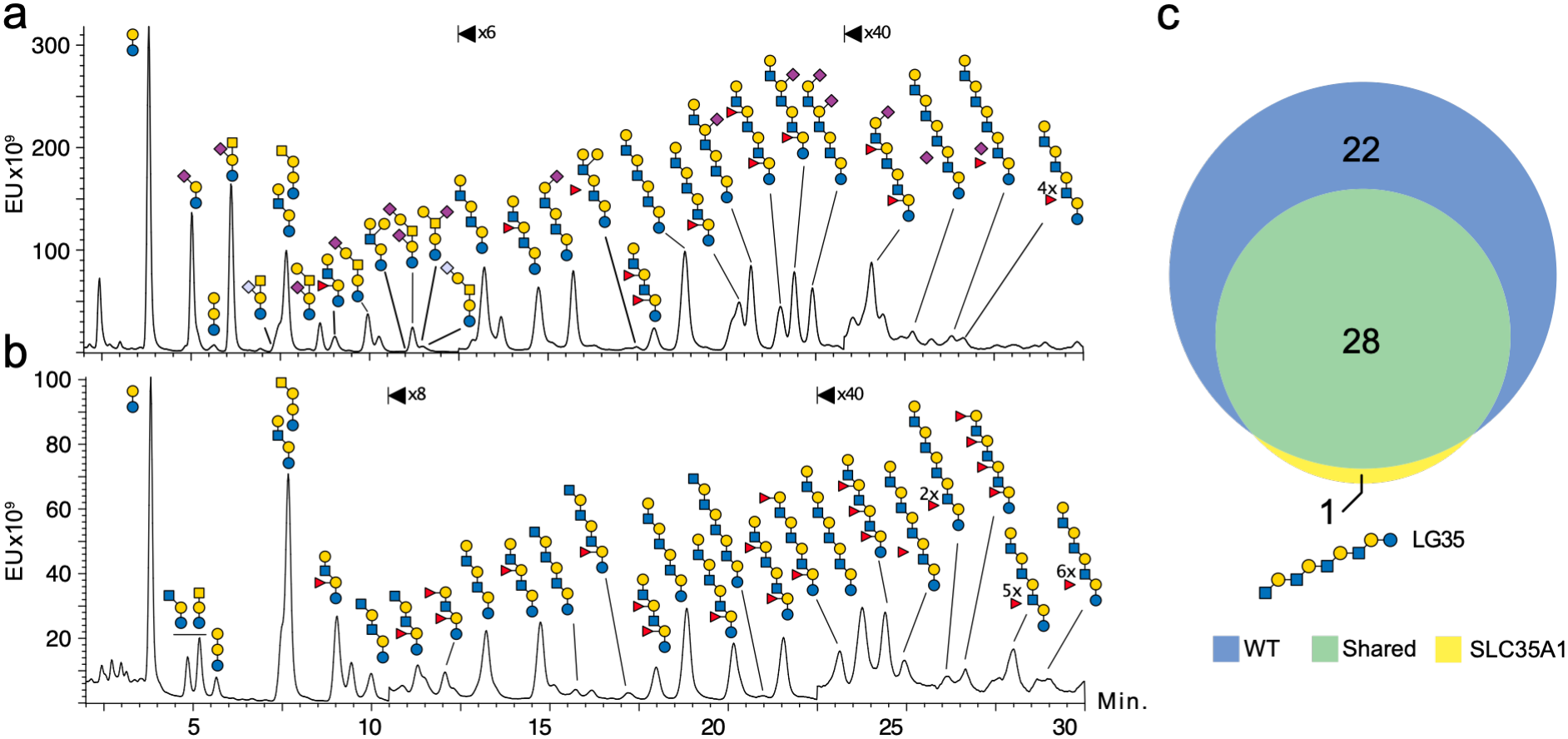
– FLR chromatograms of ProA-labeled LG purified from (a) HEK 293 and (b) HEK 293 SLC35A1-KO cell lines annotated with the major assigned compounds. Individual structures were identified based on RT, *m/z* values and MS/MS fragmentation patterns. There were manually assigned, assisted by the newly developed in-house GlycoMsHelper application^30^. All structures are shown in Table 1. (c) The Venn diagram shows that most GSL identified in HEK 293 SLC35A1-KO were retrieved in the WT strain, except the non-fucosylated, non-sialylated LG5 structure. The oligosaccharide structures were drawn according to SFNG nomenclature as follows: blue square, GlcNAc; green circle, Man; yellow circle, Gal; red triangle, Fuc; purple diamonds, Neu5Ac; light blue diamond, Neu5Gc^28^. The linkages of fucose to galactose residues are represented as α1,2 and sialic acid to galactose as α2,6 on lactosamine motifs, which are considered the most probable, but this should be confirmed by other means, outside the scope of the present report.

**Figure 5.**
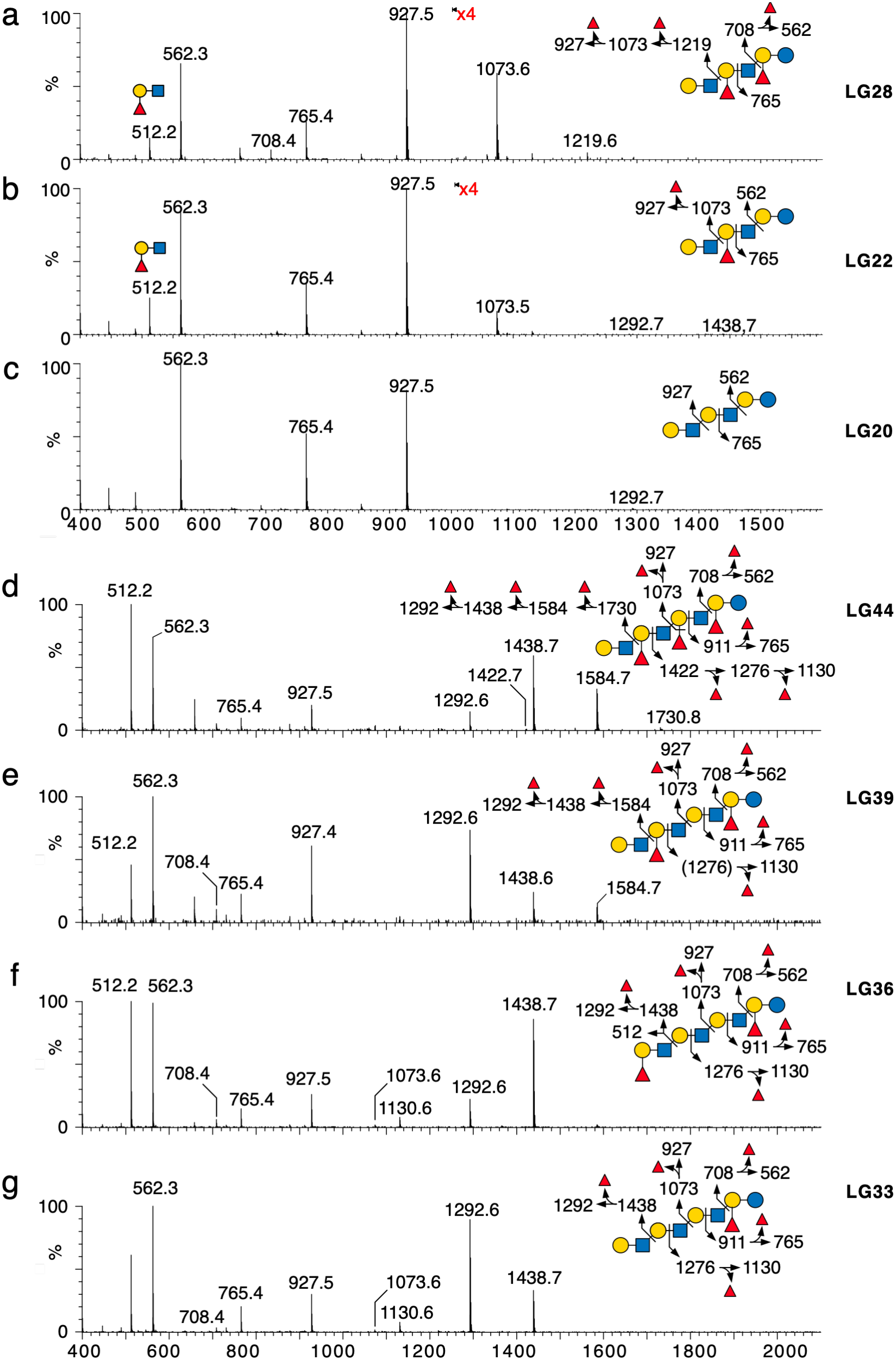
– MS/MS fragmentation patterns of fucosylated neutral oligosaccharides derived from WT HEK 293 cells demonstrate that fucose predominantly substitute internal positions. Fragmentation of (**c**) non-fucosylated, (**b**) mono-fucsylated and (**a**) di-fucosylated Lc6 derived GSL showed that fucose residues substitute either lactose or internal LacNAc disaccharide. Similarly fragmentation of mono-, di– and tri-fucosylated Lc8 derived GSL (**d-g**) showed the preeminence of fucosylated lactose, with other fucose residues possibly substituting internal LacNac, with the exception of the nLc8F2 isomer (**LG 39**) that is further substituted on the terminal non-reducing LacNAc motif.

**Figure 6.**
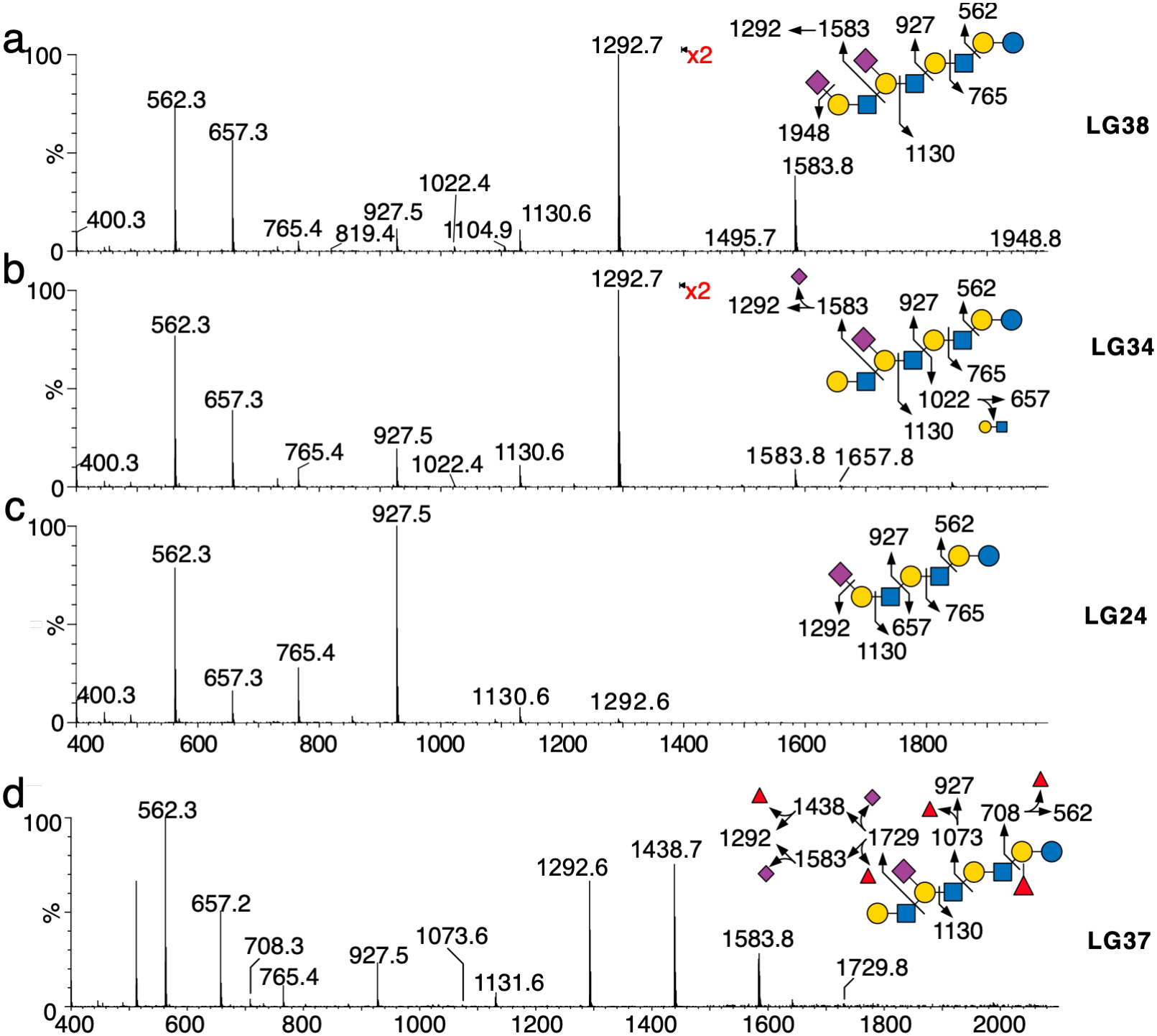
– MS/MS fragmentation patterns of sialylated oligosaccharides derived from WT HEK 293 cells. Fragmentation of mono-sialylated (**c**) Ln6 **LG24** and (**b**) Ln8 **LG34** as well as (**a**) di-sialylayed Ln8 **LG38** demonstrated that sialic acids exclusively substituted the LacNAc disaccharides in terminal or in penultimate positions, but never the internal LacNAc or the lactose. As exemplified by (**d**) **LG37**, fucosylated and sialylated GSL follows the same pattern with internally positioned fucose residues and external sialic acids.

**Table 1.** (a and b) – Composition of GSL associated glycans (**a**) LG1 to LG24 and (**b**) LG25 to LG51, isolated from HEK 293 and HEK 293 SLC35A1 deficient cell lines. RT are given in minutes. *m/z* values correspond to observed [M+H]^+^ adducts. Composition: N, HexNAc, H, Hexose, F, Fucose, S, Sialic acid. * glycans identified by GlycoMsHelper^30^. MS/MS fragmentation patterns allowed to partially establish the position of fucose and sialic acid residues along the poly-LacNAc chain of GSL. In particular, they showed that most mono– and multi-fucosylated oligosaccharides were substituted by a fucose residue on the galactose residue of the lactose disaccharide owing to the observation of a Hex2deHex fragment at *m/z* 708 as observed in **LG28**, **LG33**, **LG36**, **LG39** and **LG44** (Fig 5). Among those, two different isomers of nLc8F2 were distinguished by the presence of the second fucose residue that substitutes the galactose residue of either the external (**LG36**) or the penultima (**LG39**) LacNAc motif, the latter being the major isomer (Fig 5e and f). An exception to the presence of fucose substituted lactose was the major mono-fucosylated nLc6 isomer that showed an internal fucose residue (**LG22**) (Fig 5b). In contrast to the fucose residues, sialic acid residues were exclusively observed in terminal and penultimate positions as exemplified by the MS/MS fragmentation patterns of mono– and di-sialylated nLc6 (**LG24**) and nLc8 (**LG34** and **LG38**) isomers (Fig 6a-c). Fucose and sialic acids follow similar patterns in fucosylated and sialylated GSL in which fucose are predominantly observed in internal positions and sialic acids in xternal positions, as exemplified by the fragmentation pattern of **LG37** (Fig. 6d).

| **Glycan** | **RT** | ***m/z*** | ***Composition*** | **name** | **Structure** | **HEK293** | **SLC35A1-KO** |
|---|---|---|---|---|---|---|---|
| **LG1** | 3,8 | 562,3 | H2 | Gb2 |  | ✓ | ✓ |
| **LG2** | 5,03 | 853,4 | H2S1 | GM3 |  | ✓ |  |
| **LG3** | 4,87/5,21 | 765,4 | N2H2 | Lc3/GA2 |  | ✓ | ✓ |
| **LG4** | 5,68 | 724,4 | N3 | Gb3 |  | ✓ | ✓ |
| **LG5** | 6,13 | 1056,5 | N1H2S1 | GM2 |  | ✓ |  |
| **LG6** | 7,36 | 1072,5 | N1H2S1 | GM2Gc |  | ✓ |  |
| **LG7** | 7,65 | 927,4 | N1H3 | Gb4 |  | ✓ | ✓ |
| **LG8** | 7,65 | 927,4 | N1H3 | nLc4 |  | ✓ | ✓ |
| **LG9** | 8,63 | 1218,5 | N1H3S1 | GM1a |  | ✓ |  |
| **LG10** | 9,04 | 1073,5 | N1H3F1 | nLc4F |  | ✓ | ✓ |
| **LG11** | 9,97 | 1218,5 | N1H3S1 | GM1b |  | ✓ |  |
| **LG12** | 10 | 1130,6 | N2H3 | nLc5 |  | ✓ | ✓ |
| **LG13** | 10,82 | 1089,6 | N1H4 |  |  | ✓* | ✓* |
| **LG14** | 11,27 | 1276,6 | N2H3F1 | nLc5F |  | ✓ | ✓ |
| **LG15** | 11,31 | 1509,3 | N1H3S2 | GD1a |  | ✓ |  |
| **LG16** | 11,5 | 1218,5 | N1H3S1 | GM1α |  | ✓ |  |
| **LG17** | 11,55 | 1421,7 | N2H3S1 | nLc5S |  | ✓* |  |
| **LG18** | 11,63 | 1234,5 | N1H3S1 | GM1bGc |  | ✓ |  |
| **LG19** | 12,04 | 1219,6 | N1H3F2 | nLc4F2 |  | ✓ | ✓ |
| **LG20** | 13,2 | 1292,5 | N2H4 | nLc6 |  | ✓ | ✓ |
| **LG21** | 13,77 | 1509,5 | N1H3S2 | GD1b |  | ✓ |  |
| **LG22** | 14,72 | 1438,5 | N2H4F1 | nLc6F |  | ✓ | ✓* |
| **LG23** | 15,45 | 1495,6 | N3H4 |  |  | ✓* | ✓* |
| **LG24** | 15,73 | 1583,3 | N2H4S1 | nLc6S |  | ✓ |  |
| **Glycan** | **RT** | ***m/z*** | ***Composition*** | **name** | **Structure** | **HEK293** | **SLC35A1-KO** |
| **LG25** | 16,67 | 1454,6 | N2H5 |  |  | ✓* | ✓* |
| **LG26** | 17,2 | 1641,6 | N3H4F1 | nLc7F |  | ✓* | ✓* |
| **LG27** | 17,55 | 1600,6 | N2H5F1 |  |  | ✓* | ✓* |
| **LG28** | 17,97 | 1584,5 | N2H4F2 | nLc6F2 |  | ✓ | ✓ |
| **LG29** | 18,03 | 1786,6 | N3H4S1 | nLc7S |  | ✓* |  |
| **LG30** | 18,37 | 1729,8 | N2H4F1S1 | nLc6FS1 |  | ✓* |  |
| **LG31** | 18,83 | 1657,5 | N3H5 | nLC8 |  | ✓ | ✓ |
| **LG32** | 19,4 | 1874,8 | N2H4S2 | nLc6S2 |  | ✓* |  |
| **LG33** | 20,35 | 1803,4 | N3H5F1 | nLc8F |  | ✓ | ✓ |
| **LG34** | 20,73 | 1948,7 | N3H5S1 | nLc8S |  | ✓ |  |
| **LG35** | 20,85 | 1860,6 | N4H5 | nLc9 |  |  | ✓* |
| **LG36** | 21,53 | 1949,7 | N3H5F2 | nLc8F2a |  | ✓ | ✓ |
| **LG37** | 21,95 | 2094,7 | N3H5F1S1 | nLc8FS |  | ✓ |  |
| **LG38** | 22,5 | 2239,7 | N3H5S2 | nLc8S2 |  | ✓ |  |
| **LG39** | 23,18 | 1949,7 | N3H5F2 | nLc8F2b |  | ✓ | ✓ |
| **LG40** | 23,56 | 2110,9 | N3H6S1 |  |  | ✓* |  |
| **LG41** | 23,81 | 2022,9 | N4H6 | nLc10 |  | ✓ | ✓ |
| **LG42** | 24,12 | 2240,7 | N3H5F2S1 | nLc8F2S |  | ✓ |  |
| **LG43** | 24,21 |  | N3H6F1S1 |  |  | ✓* |  |
| **LG44** | 24,5 | 2095,9 | N3H5F3 | nLc8F3 |  | ✓ | ✓ |
| **LG45** | 24,9 | 2169 | N4H6F1 | nLc10F |  | ✓ | ✓ |
| **LG46** | 25,8 | 2314 | N4H6S1 | nLc10S |  | ✓ |  |
| **LG47** | 26,1 | 2315 | N4H6F2 | nLc10F2 | 2x | ✓ | ✓ |
| **LG48** | 26,34 | 2460 | N4H6F1S1 | nLc10FS |  | ✓ |  |
| **LG49** | 26,7 | 2242 | N3H5F4 | nLc8F4 | 4x | ✓ | ✓ |
| **LG50** | 28 | 2388,1 | N3H5F5 | nLc8F5 | 5x | ✓ | ✓ |
| **LG51** | 28,95 | 2534,1 | N3H5F6 | nLc8F6 | 6x | ✓ | ✓ |

Similar analysis of the GSL isolated from the SLC35A1-KO strain allowed the identification of 29 GSL that were all except one, retrieved in the WT strain (Fig. 4b and 4c). They were all devoid of sialic acids, as expected for a cell line deficient in the synthesis of CMP-N-acetylneuraminate transmembrane transporter that is required for the biosynthesis of cell surface sialylated glycans. Accordingly, a previous study reported the decrease of GM3 content in CHO cells deficient in the synthesis of SLC35A1, however, CHO cells do not synthesize other gangliosides than GM3^32,33^. A more recent study has reported that a HEK 293 SLC35A1-KO cell line synthetised a lower amount of gangliosides but the TLC analysis did not allow to quantify or observed the vast diversity of GSL as in LC-FLR-MS/MS. However, the absence of sialylated GSL allowed a more confident assignment of several neutral ProA-LG that we co-eluting with sialylated ones in WT cell line.

A marked increase in the signal at RT 7.65 min, identified as a mixture of non-sialylated ganglioside G01 and globoside Gb4, can be observed when compared to HEK 293 cells. This demonstrates the accumulation of the non-sialylated precursor of all gangliosides in the absence of sialic acid transfer. Conversely, no accumulation of the neutral lacto-series GSL was observed in the absence of sialic acid, and the relative quantities were found to be highly similar to those observed in HEK 293 cells, thus suggesting a tight regulation of the synthesis of neutral GSL.

### Analysis of cellular *N*-glycans

In parallel to GSL derived L-glycans, the analysis *N*-glycans purified from HEK 293 cells by LC-FLR-MS in similar experimental conditions revealed a very complex pattern composed of 86 identified *N*-glycans with distinct structures, as established by unique combination of [M+H]^+^ *m/z* values between 968,5 (N2H2) and 3901,7 (N6H7F1S4), RT between 7,00 and 32,07 min. and MS/MS pattern (Fig. 7a, Table 2). Out of these, 6 were identified as paucimannosylated *N-*glycans (Man_<5_GlcNAc2Fuc_0-1_), 10 to oligomannosylated types (Man_5-9_GlcNAc2Fuc_0-1_), 40 to hybrid/complex types and 30 to sialylated hybrid complex, substituted by 1 to 4 sialic acids. In contrast to L-glycans, no Neu5Gc could be unambiguously identified as substituting *N*-glycans. Complex *N-*glycans were characterized as multi-antennary, from bi- to tetra-antennary, mostly core fucosylated and substituted by 0 to 4 sialic acids. Similar analysis done on HEK 293 SLC35A1-KO cell line showed a very similar pattern characterized by 60 identified *N*-glycans, albeit for the almost total disappearance of sialylated glycans. This only leaves similar pauci– and oligo-mannosylated type *N*-glycans (6 and 10 *N*-glycans), as well as 41 neutral hybrid and complex type *N*-glycans (Fig. 7b and Table 2). In addition, high sensitivity MS analysis allowed us to observe low amount of three sialylated *N*-glycans identified as mono, di– and tri-sialylated *N*-glycans with N2H5F1S, N2H5F1S2 and N5H6S3 compositions at *m/z* 2298,1, 2589,2 and 3099,5 respectively. All 60 NG identified in the SLC35A1-KO strain have been retrieved in the wild-type cell line.

**Figure 7.**
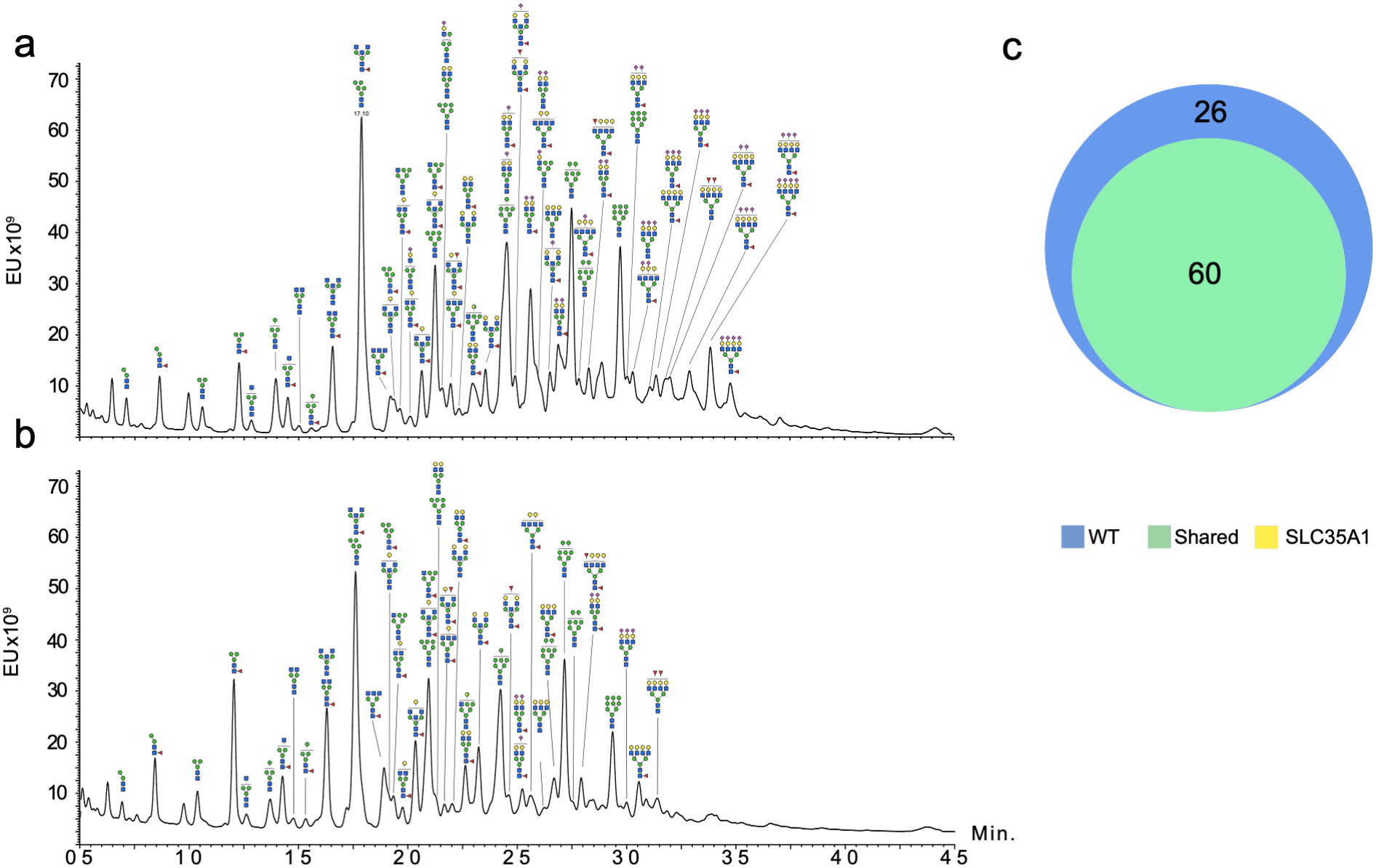
– FLR chromatograms of ProA-labeled NG purified from (a) HEK 293 and (b) HEK 293 SLC35A1-KO cell lines annotated with the major assigned compounds. Individual structures were identified based on RT, m/z values and MS/MS fragmentation patterns. All 86 structures are shown in Table 2. (c) The Venn diagram shows that all 60 NG identified in HEK 293 SLC35A1-KO were retrieved in the WT strain.

**Table 2.** – Composition of *N*-glycans (**a**) NG1 to NG29; (**b**) G30 to NG59; (**c**) NG60 to NG86 isolated from HEK 293 and HEK 293 SLC35A1 deficient cell line. RT are given in minutes. *m/z* values correspond to observed [M+H]^+^ adducts. Composition: N, HexNAc, H, Hexose, F, Fucose, S, Sialic acid.

| **Glycan** | **RT** | ***m/z*** | **Composition** | **Oxford Notation Name** | **Structure** | **HEK293** | **SLC35A1-KO** |
|---|---|---|---|---|---|---|---|
| **NG1** | 7,00 | 968,5 | N2H2 | M2 |  | ✓ | ✓ |
| **NG2** | 8,43 | 1114,6 | N2H2F1 | FM2 |  | ✓ | ✓ |
| **NG3** | 10,27 | 1130,6 | N2H3 | M3 |  | ✓ | ✓ |
| **NG4** | 11,83 | 1276,7 | N2H3F1 | FM3 |  | ✓ | ✓ |
| **NG5** | 12,37 | 1333,7 | N3H3 | A1 |  | ✓ | ✓ |
| **NG6** |  | 1292,7 | N2H4 | M4 |  | ✓ | ✓ |
| **NG7** | 13,93 | 1479,8 | N3H3F1 | FA1 |  | ✓ | ✓ |
| **NG8** | 14,42 | 1536,7 | N4H3 | A2 |  | ✓ | ✓ |
| **NG9** | 14,95 | 1438,7 | N2H4F1 | FM4 |  | ✓ | ✓ |
| **NG10** | 15,85 | 1682,8 | N4H3F1 | F1A2 |  | ✓ | ✓ |
| **NG11** |  | 1739,9 | N5H3 | A2B |  | ✓ | ✓ |
| **NG12** | 17,10 | 1454,7 | N2H5 | M5 |  | ✓ | ✓ |
| **NG13** |  | 1885,9 | N5H3F1 | FA2B |  | ✓ | ✓ |
| **NG14** | 18,33 | 1885,9 | N5H3F1 | FA3 |  | ✓ | ✓ |
| **NG15** |  | 2089,0 | N6H3F1 | FA3B |  | ✓ | ✓ |
| **NG16** | 18,48 | 1901,9 | N5H4 | A2BG1 |  | ✓ | ✓ |
| **NG17** |  | 1600,8 | N2H5F1 | FM5 |  | ✓ | ✓ |
| **NG18** | 18,75 | 1844,9 | N4H4F1 | FA2G1 |  | ✓ | ✓ |
| **NG19** |  | 1657,8 | N3H5 | A1M2 |  | ✓ | ✓ |
| **NG20** |  | 1901,9 | N5H4 | A2BG1 |  | ✓ | ✓ |
| **NG21** | 19,18 | 1844,9 | N4H4F1 | FA2G1 |  | ✓ | ✓ |
| **NG22** |  | 1786,8 | N3H4S1 | A1G1S1 |  | ✓ |  |
| **NG23** |  | 1932,9 | N3H4F1S1 | FA1G1S1 |  | ✓ |  |
| **NG24** |  | 1657,8 | N3H5 | A1M2 |  | ✓ | ✓ |
| **NG25** | 19,68 | 2048,0 | N5H4F1 | FA2BG1 |  | ✓ | ✓ |
| **NG26** |  | 2089,0 | N6H3F1 | FA4 |  | ✓ | ✓ |
| **NG27** | 20,25 | 1616,8 | N2H6 | M6 |  | ✓ | ✓ |
| **NG28** |  | 2048,0 | N5H4F1 | FA2BG1 |  | ✓ | ✓ |
| **NG29** |  | 1803,9 | N3H5F1 | FA1M2 |  | ✓ | ✓ |
| **Glycan** | **RT** | ***m/z*** | **Composition** | **Oxford Notation Name** | **Structure** | **HEK293** | **SLC35A1-KO** |
| **NG30** | 20,55 | 1616,8 | N2H6 | M6 |  | ✓ | ✓ |
| **NG31** |  | 1860,9 | N4H5 | A2G2 |  | ✓ | ✓ |
| **NG32** |  | 1948,9 | N3H5S1 | A1M1G1S1 |  | ✓ |  |
| **NG33** |  | 1932,9 | N3H4F1S1 | FA1G1S1 |  | ✓ |  |
| **NG34** |  | 2048,0 | N5H4F1 | FA3G1 |  | ✓ | ✓ |
| **NG35** |  | 2339,1 | N5H4F1S1 | FA2BG1S1 |  | ✓ |  |
| **NG36** |  | 2048,0 | N5H4F1 | FA3G1 |  | ✓ | ✓ |
| **NG37** |  | 2194,1 | N5H4F2 | FA2BF1G1 |  | ✓ | ✓ |
| **NG38** |  | 2251,1 | N6H4F1 | FA3BG1 |  | ✓ | ✓ |
| **NG39** | 21,28 | 2064,0 | N5H5 | A2BG2 |  | ✓ | ✓ |
| **NG40** |  | 2007,0 | N4H5F1 | FA2G2 |  | ✓ | ✓ |
| **NG41** |  | 2251,1 | N6H4F1 | FA2G1L1 |  | ✓ | ✓ |
| **NG42** | 21,87 | 2007,0 | N4H5F1 | FA2G2 |  | ✓ | ✓ |
| **NG43** |  | 1819,9 | N3H6 | A1G1M2/A1M3 |  | ✓ | ✓ |
| **NG44** |  | 2152,0 | N4H5S1 | A2G2S1 |  | ✓ |  |
| **NG45** |  | 1948,9 | N3H5S1 | A1M1G1S1 |  | ✓ |  |
| **NG46** | 22,42 | 2210,1 | N5H5F1 | FA2BG2 |  | ✓ | ✓ |
| **NG47** | 23,33 | 1778,8 | N2H7 | M7 |  | ✓ | ✓ |
| **NG48** |  | 2152,0 | N4H5S1 | A2G2S1 |  | ✓ |  |
| **NG49** |  | 2298,1 | N4H5F1S1 | FA2G2S1 |  | ✓ |  |
| **NG50** | 23,68 | 2356,1 | N5H5F2 | FA2BF1G2 |  | ✓ | ✓ |
| **NG51** |  | 2501,2 | N5H5F1S1 | FA2BG2S1 |  | ✓ |  |
| **NG52** |  | 1778,8 | N2H7 | M7 |  | ✓ | ✓ |
| **NG53** |  | 2413,1 | N6H5F1 | FA3BG2 |  | ✓ | ✓ |
| **NG54** |  | 2298,1 | N4H5F1S1 | FA2G2S1 |  | ✓ | ✓ |
| **NG55** |  | 2589,2 | N4H5F1S2 | FA2G2S2 |  | ✓ | ✓ |
| **NG56** | 24,67 | 2111,0 | N3H6S1 | A1M2G1S1 |  | ✓ |  |
| **NG57** |  | 2413,1 | N6H5F1 | FA4G2 |  | ✓ | ✓ |
| **NG58** |  | 2443,1 | N4H5S2 | A2G2S2 |  | ✓ |  |
| **NG59** |  | 2356,1 | N2H5F2 | FA3F1G2 |  | ✓ | ✓ |
| **Glycan** | **RT** | ***m/z*** | **Composition** | **Oxford Notation Name** | **Structure** | **HEK293** | **SLC35A1-KO** |
| **NG60** | 25,18 | 2501,2 | N5H5F1S1 | FA2BG2S1 |  | ✓ |  |
| **NG61** |  | 2226,0 | N5H6 | A3G3 |  | ✓ | ✓ |
| **NG62** | 25,53 | 2589,2 | N2H5F1S2 | FA2G2S2 |  | ✓ |  |
| **NG63** |  | 1940,9 | N2H8 | M8 |  | ✓ | ✓ |
| **NG64** |  | 2371,1 | N5H6F1 | FA3G3 |  | ✓ | ✓ |
| **NG65** |  | 2575,2 | N6H6F1 | FA3BG3 |  | ✓ | ✓ |
| **NG66** | 26,12 | 1940,9 | N2H8 | M8 |  | ✓ | ✓ |
| **NG67** | 26,43 | 1940,9 | N2H8 | M8 |  | ✓ | ✓ |
| **NG68** |  | 2866,3 | N6H6F1S1 | FA4G3S1 |  | ✓ |  |
| **NG69** | 26,85 | 2589,2 | N2H5F1S2 | FA2G2S2 |  | ✓ | ✓ |
| **NG70** |  | 2721,2 | N6H6F2 | FA4F1G3 |  | ✓ | ✓ |
| **NG71** | 28,50 | 2103,0 | N2H9 | M9 |  | ✓ | ✓ |
| **NG72** |  | 2954,3 | N5H6F1S2 | FA3G3S2 |  | ✓ |  |
| **NG73** | 28,73 | 3157,4 | N6H6F1S2 | FA4G3S2 |  | ✓ |  |
| **NG74** |  | 3099,5 | N5H6S3 | A3G3S3 |  | ✓ | ✓ |
| **NG75** | 29,48 | 2737,2 | N6H7F1 | FA4G4 |  | ✓ | ✓ |
| **NG76** |  | 3245,5 | N5H6F1S3 | FA3G3S3 |  | ✓ |  |
| **NG77** | 29,73 | 3245,4 | N5H6F1S3 | FA3G3S3 |  | ✓ |  |
| **NG78** |  | 2940,3 | N7H7F1 | FA4BG4 |  | ✓ | ✓ |
| **NG79** |  | 3028,4 | N6H7F1S1 | FA4G4S1 |  | ✓ |  |
| **NG80** |  | 3231,4 | N7H7F1S1 | FA4BG4S1 |  | ✓ |  |
| **NG81** |  | 2883,3 | N6H7F2 | A4F2G4 |  | ✓ | ✓ |
| **NG82** |  | 3319,5 | N6H7F1S2 | FA4G4S2 |  | ✓ |  |
| **NG83** |  | 3522,6 | N7H7F1S2 | FA4BG4S2 |  | ✓ |  |
| **NG84** | 31,17 | 3610,6 | N6H7F1S3 | FA4G4S3 |  | ✓ |  |
| **NG85** | 32,07 | 3901,7 | N6H7F1S4 | FA4G4S4 |  | ✓ |  |
| **NG86** |  | 3610,6 | N6H7F1S3 | FA4G4S3 |  | ✓ |  |

### Analysis of cellular *O*-glycans

Finally, *O*-glycans released from glycopeptides following treatment with PNGase F were analysed in a similar manner to compare the *O*-glycosylation profiles of HEK 293 and HEK-293 SLC35A1-KO cell lines. In order to generate oligosaccharides suitable for labelling with ProA, *O-*glycans were released from glycopeptides through a non-reductive β-elimination process with DBU. Following this, the labelling of the *O*-glycans with ProA was carried out, and the purification of the labelled glycopeptides was performed using CMB^4^. The analysis of *O*-glycans isolated from HEK 293 cells using LC-FLR-MS/MS has enabled the identification of height signals associated with mucin type *O*-glycans, with a [M+H]^+^ *m/z* value ranging from 603.3 to 1550.6 (Fig. 8a, Table 3). Of these, five were identified to be sialylated. Of note, an intense signal was detected at RT 10.26 minutes with a [M+H]⁺ *m/z* value of 562.3, and this was assigned to Hex2-ProA. The presence of this compound does not align with mucin-type *O*-glycans or any other O-linked glycan that can be observed in significant quantities in cells. Multiple independent experiments demonstrated the presence of this signal in varying proportions, while the levels of *O*-glycans remained consistent. This strongly indicates that the signal originates from a partial release of malto-oligosaccharide from the cellulose beads. Retrospectively, we thus hypothesized that the same signal previously observed in the GSL sample may, at least partly considering that Lacto-ceramide (**LG1**) with the same *m/z* value is a well know GSL, originate from CMB contamination.

**Figure 8.**
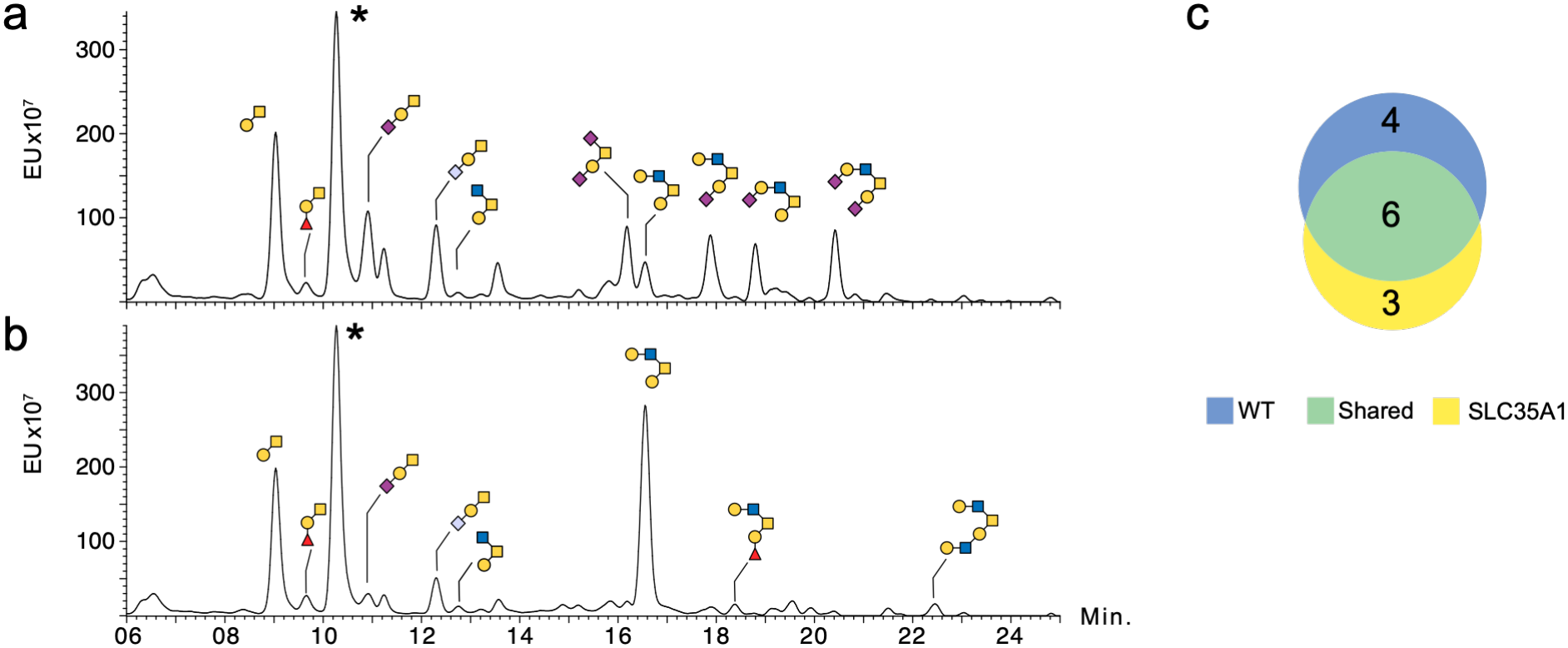
– FLR chromatograms of ProA-labeled OG purified from (a) HEK 293 and (b) HEK 293 SLC35A1-KO cell lines annotated with the major assigned compounds. (c) distribution of OG in HEK 293 and SLC35A1-KO cell lines Individual structures were identified based on RT, *m/z* values and MS/MS fragmentation patterns. All structures are shown on Table 3

**Table 3.** – Composition of *O*-glycans (OG1 to OG13) isolated from HEK 293 and HEK 293 SLC35A1 deficient cell line. RT are given in minutes. *m/z* values correspond to observed [M+H]^+^ adducts. Composition: N, HexNAc, H, Hexose, F, Fucose, S, Sialic acid

| **Glycan** | **RT** | ***m/z*** | ***Composition*** | **Structure** | **HEK293** | **SLC35A1-KO** |
|---|---|---|---|---|---|---|
| **OG1** | 9,03 | 603,3 | N1H1 |  | ✓ | ✓ |
| **OG2** | 9,75 | 749,4 | N1H1F1 |  | ✓ | ✓ |
| **OG3** | 10,92 | 894,3 | N1H1S1 |  | ✓ | ✓ |
| **OG4** | 12,3 | 910,3 | N1H1S1 |  | ✓ | ✓ |
| **OG5** | 12,73 | 806,4 | N2H1 |  | ✓ | ✓ |
| **OG6** | 16,18 | 1185 | N1H1S2 |  | ✓ |  |
| **OG7** | 16,55 | 968,4 | N2H2 |  | ✓ | ✓ |
| **OG8** | 17,88 | 1259,5 | N2H2S1 |  | ✓ |  |
| **OG9** | 18,46 | 1114,5 | N2H2F1 |  |  | ✓ |
| **OG10** | 18,8 | 1259,5 | N2H2S1 |  | ✓ |  |
| **OG11** | 20,42 | 1550,6 | N2H2S2 |  | ✓ |  |
| **OG12** | 22,49 | 1333,6 | N3H3 |  |  | ✓ |
| **OG13** | 27,77 | 1479,6 | N3H3F1 |  |  | ✓ |

Combination of *m/z* values, MS/MS data and prior knowledge of *O*-glycans biosynthetic pathways allowed to confidently identify 13 *O*-glycans from both cell lines, that were, for part of them, differently expressed in the two cell lines. Out of these, we have identified the three neutral *O*-glycans as core-1 Galβ1,3GalNAc (**OG1**), core 2 Galβ1,3(GlcNAcβ1,6)GalNAc (**OG5**) and extended core 2 Galβ1,3(Galβ1,4GlcNAcβ1,6)GalNAc (**OG7**). Core 1 and elongated core 2 could then be substituted by one or two Neu5Ac resides on the terminal galactose residues to make monosialylated Neu5Acα2,3Galβ1,3GalNAc (**OG3**), Neu5Acα2,3Galβ1,3(Galβ1,4GlcNAcβ1,6)GalNAc (**OG8**) and Galβ1,3(Neu5Acα2,3Galβ1,4GlcNAcβ1,6)GalNAc (**OG10**) as well as disialylated Neu5Acα2,3Galβ1,3(Neu5Acα2,6)GalNAc (**OG6**) and Neu5Acα2,3Galβ1,3(Neu5Acα2,3Galβ1,4GlcNAcβ1,6)GalNAc (**OG11**). In addition, a single Neu5Gc substituted core 1 *O*-glycan at *m/z* 910,3 (**OG4**) was identified as Neu5Gcα2,3Galβ1,3GalNAc, that was tentatively associated to a contamination from the serum. In contrast, the *O-*glycan profile of the HEK 293 SLC35A1-KO cell line was much simpler and comprised nine *O*-glycans, dominated by neutral core 1 (**OG1**) and neutral core 2 (**OG7**) (Fig. 8b). The core 2 sialylated *O*-glycans **OG8**, **OG10** and **OG11**, as well as the di-sialylated core 1 **OG6**, could not be detected, while the relative amount of **OG3** strongly diminished. Conversely, the relative abundance of **OG7** increased considerably in HEK 293 SLC35A1-KO compared to HEK 293. This is consistent with the accumulation of the biosynthetic intermediate of **OG8**, **OG10** and **OG11** in the absence of the sialic acid donor substrate. We also could observe the persistence of Neu5Gc containing **OG4**, which confirmed its exogenous origin, most certainly from serum, as previously hypothesized. Finally, we also observed a family of very minor fucosylated *O*-glycans predominantly bearing a fucose residue on the Galβ13GalNAc residue of core 1 (**OG2**) and extended core 2 (**OG9**). Another very minor one corresponding to the fucosylation of neutral **OG12** was identified (**OG13**), but the position of the fucose residue could not be established. Only **OG2** could be observed in both cell lines, whereas **OG9** and **OG13** could only be detected in HEK 293 SLC35A1-KO (Fig. 8c).

## Conclusion

We have demonstrated that CMB can be successfully used as a rapid, efficient and cost-effective method of purifying fluorescently labelled glycans from both pure glycoproteins and complex biofluids, as well as total cell culture mixtures. When used on soluble glycoproteins such as IgG or total serum glycoproteins, the combination of CMB purification and analysis by LC-FLR-MS favourably compares to the standards methods of *N*-glycan analysis and delivers comparable profiles. When used in conjunction with sequential methodologies for the purification of cell glycans, it enables full glycome analysis of biologically relevant models with superior results compared to usually used methods and allows the glycan synthetic capacity of different cell lines to be compared with high precision. The total glycome of HEK 293 cells has been previously established following the sequential purification of GSL and N– and *O*-glycans and their analysis as permethylated derivatives by nanospray ionisation mass spectrometry (NSI-MS) analysis and total ion monitoring (TIM)^24^. This study allowed to identify a total of 38 MS signals associated to *N*-glycans, 13 to mucin-type *O*-glycans and 12 to GSLS, as compared to 88 NG, 13 OG and 51 GSL in the present study. Out of the 38 *N*-glycans previously identified, 36 have been retrieved in the present work. One of the two missing *N*-glycans is the so called Glc_1_Man_9_GlcNAc_2_, considered to be a biosynthetic intermediate from the endoplasmic reticulum, and the other one a fucosylated LacdiNAc substituted *N-*glycans. Both sets of data identified the mono-fucosylated tetra-antennary, tetra sialylated FA4G4S4 *N*-glycans (**NG86** in the present report) as the *N*-glycan with the highest molecular mass. Additional 47 NG identified in the present study consist of declinations of those previously identified with different combinations of branching, fucose and sialic acids substitutions, which thus confirms and deepens previous report. As for the *O*-glycans, both reports identified the same major *O*-glycans as being the mono and di-sialylated core-1 OG (OG3 and OG6) as well as mono-sialylated extended core 1 (**OG8**, **OG10**, **OG11**), demonstrating again consistent compositions. However, analysis of permethylated glycans allowed to identify five very minor molecules that where not observed in the present study mostly including fucosylated *O*-glycans that could be further sialylated. One should mention here that not only the analysis method, but also the method to release *O*-glycans differ in the two studies: non-reducing β-elimination using DBU as super-base for the present one and reducing β-elimination for the previous one. Although the non-reducing β-elimination has the advantage of releasing glycans that are amenable to labelling with a fluorescent probe that greatly improves the detection sensitivity in LC-MS, reductive β-elimination is still the gold standard in terms of efficiency of *O*-glycan release. Finally, the most dramatic differences were observed when analysing glycosphingolipids following enzymatic oligosaccharide release from the ceramide moiety, and labelling with ProA. This allowed us to identify 51 glycan moieties by LC-FLRMS, compared to 12 identified by intact permethylated GSL analysis^24^. The LC-FLR-MS analysis of CMB purified GSL-derived glycans not only allowed to identify major GSLs, including ganglioside and globosides, and to easily discriminate their isomers, but also to observe and at least partially sequence a large number of minor lacto-series GSL that are on vast majority overlooked by most studies, despite their potential biological relevance.

When compared to proteomics and genomics, the absence of a template, the high structural diversity of glycans, and frequent branching and microheterogeneity create major analytical and informatic challenges. As a result, despite recent technological breakthroughs, glycomics relies on a broader and less standardized set of methods, including mass spectrometry, chromatography, exoglycosidase mapping, lectin assays, and derivatization-based strategies, which makes routine high-throughput analysis more difficult to implement consistently^34,35^. At the present time, not a single methodological pipeline has the capacity to resolve the sheer structural diversity of glycans. These multiple approaches all have cons and pros that are usually highly dependent, not only on the nature of glycan targets, but also the final objectives of the study and the technological environment in which it is conducted. For example, when compared to LC-FLR-MS/MS analysis of fluorescently labelled glycans, the analysis of permethylated glycans by MALDI-MS or ESI-MS provides more informative MS/MS fragmentation, enabling the straightforward differentiation of linkage patterns such as type 1 and 2 LacNAc, the linkage of fucose residues, and branching patterns. However, this method requires the use of a highly toxic reagent (methyl iodide) and specialised equipment, which is rarely found in biology laboratories nowadays^21,36^. On the other hand, PGC-LC-MS/MS analysis of native glycans potential offers far superior chromatographic separation capacity compared to HILIC LC-FLR–MS/MS analysis of fluorescently labelled glycans. However, standardising and running the LC is generally much more complex and is therefore usually only possible in highly specialised glycobiology laboratories, making it difficult to implement in other laboratories. In conclusion, we propose that combining CMB purification with LC-FLR-MS/MS analysis provides a robust, comprehensive and easily implementable methodology for analysing oligosaccharides. This approach provides access to a wide range of structural details of minor glycans, irrespective of their origin.

## AVAILABILITY STATEMENT

The raw data of LC-FLR-MS/MS data from N-glycans, O-glycans and GSL analyses of HEK293 and HEK293 SLC35A1-KO cell lines SLC are fully available on GlycoPost at https://glycopost.glycosmos.org/preview/12361912936ac78e5a79990 (pincode 3583).

## ABBREVIATION LIST

2-AA: 2-Aminobenzoic acid
2-AB: 2-Aminobenzamide
ACN: Acetonitrile
CMB: Cellulose Magnetic Beads
CMP: Cytidine monophosphate
DBU: 1,8-Diazabicyclo[5.4.0]undec-7-ene
DTT: Dithiothreitol
EGCase: Endoglycoceramidase
FLR: Fluorescence
Gb3: Globotriaosylceramide
Gb4: Globotetrasylceramide
GM1: Ganglioside GM1
GM2: Ganglioside GM2
GM3: Ganglioside GM3
GD1: Ganglioside GD1
GSL: Glycosphingolipid
HEK 293: Human Embryonic Kidney 293 cell line
HILIC: Hydrophilic Interaction Liquid Chromatography
IgG: Immunoglobulin G
LC: Liquid Chromatography
LG: Glycosphingolipid-derived glycan (L-glycan)
MCC: Microcrystalline Cellulose
MS: Mass Spectrometry
MS/MS: Tandem Mass Spectrometry
Neu5Ac: *N*-Acetylneuraminic acid
Neu5Gc: *N*-Glycolylneuraminic acid
NG: *N*-Glycan
NP-40: Nonidet P-40
OG: *O*-Glycan
PBS: Phosphate-Buffered Saline
PNGase F: Peptide-N4-(N-acetyl-β-glucosaminyl)asparagine amidase F
ProA: Procainamide
RFMS: RapiFluor-MS
RT: Retention Time
SLC35A1: Solute Carrier Family 35 Member A1 (CMP-sialic acid transporter)
SPE: Solid-Phase Extraction
TIC: Total Ion Current
UPLC: Ultra Performance Liquid Chromatography
NH₄HCO₂: Ammonium formate
LM CE Ramp: Low Mass Collision Energy Ramp
HM CE Ramp: High Mass Collision Energy Ramp

## Supplementary material

Supplementary figures: FigS1 to S3

**Figure S1.**
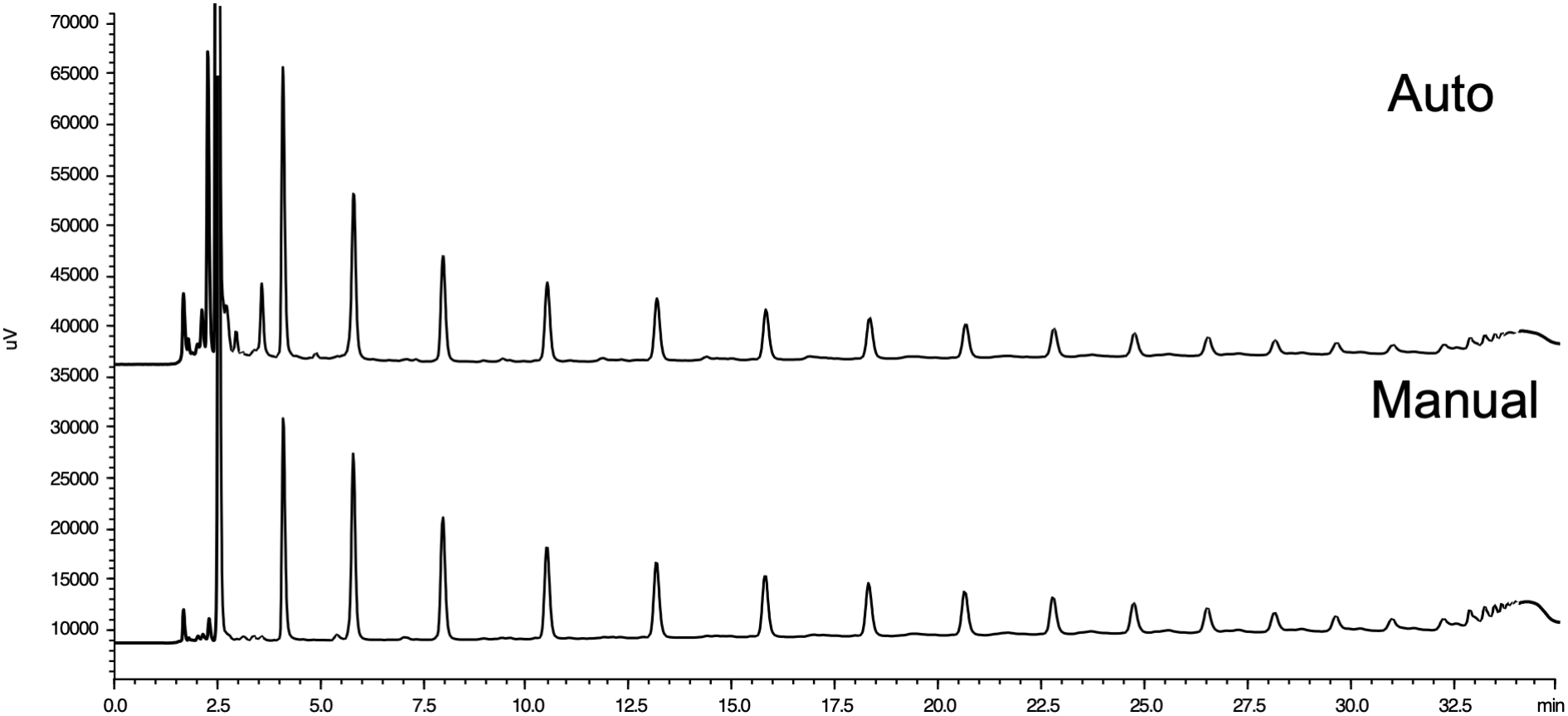
Comparison of robot-assisted and manually proceeded preparation. The labelling and purification of ProA-labeled isomalto-oligosaccharides were conducted in triplicate experiments.

**Figure S2.**
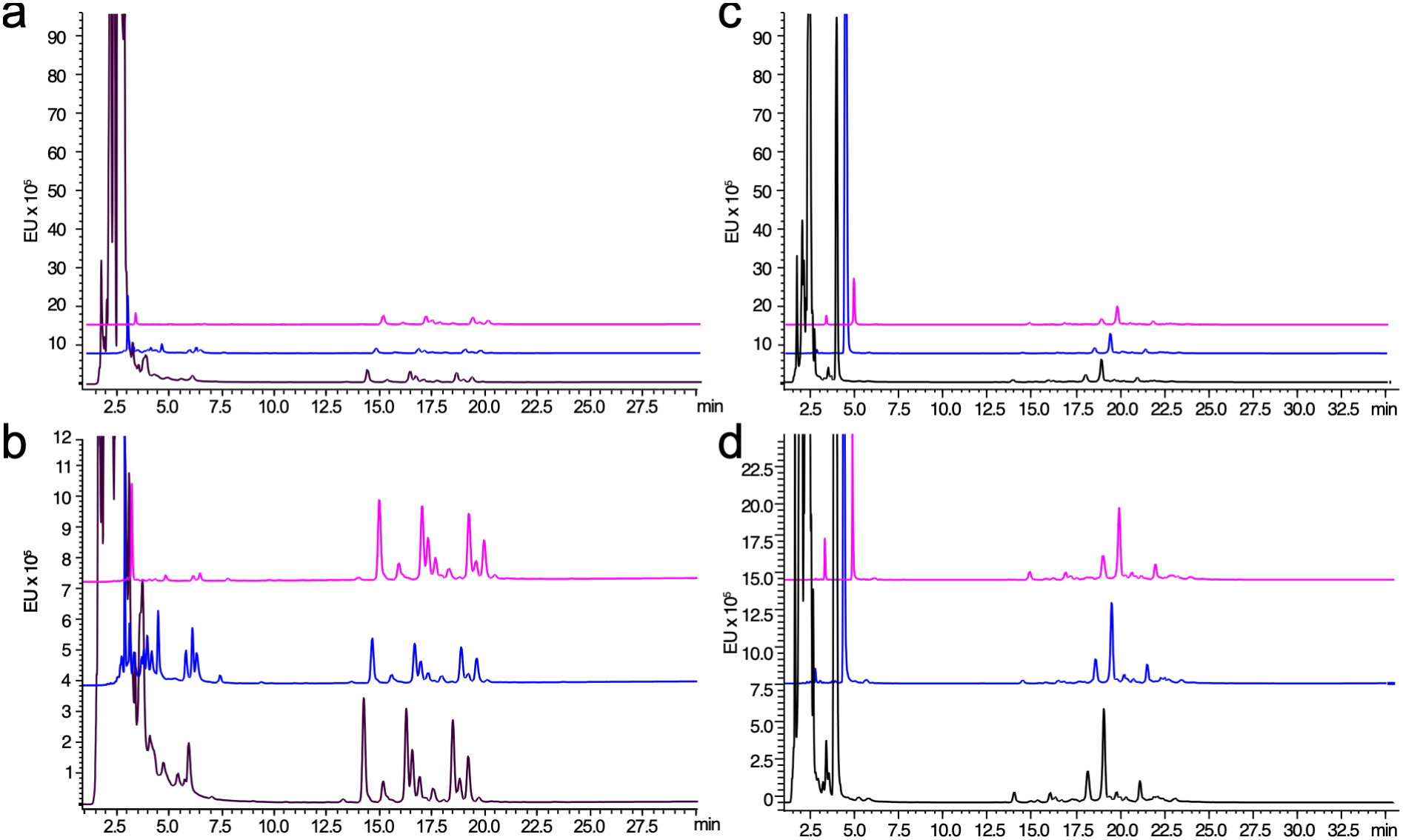
– Comparison of LC-FLR analysis of *N*-glycans derived with ProA isolated from IgG (a, b) or Human serum (c, d) without prior purification (black), after HILIC-SPE purification (blue) or after CMB purification (red) at full scale (a, c) or zoomed (b, d) intensities.

**Figure S3.**
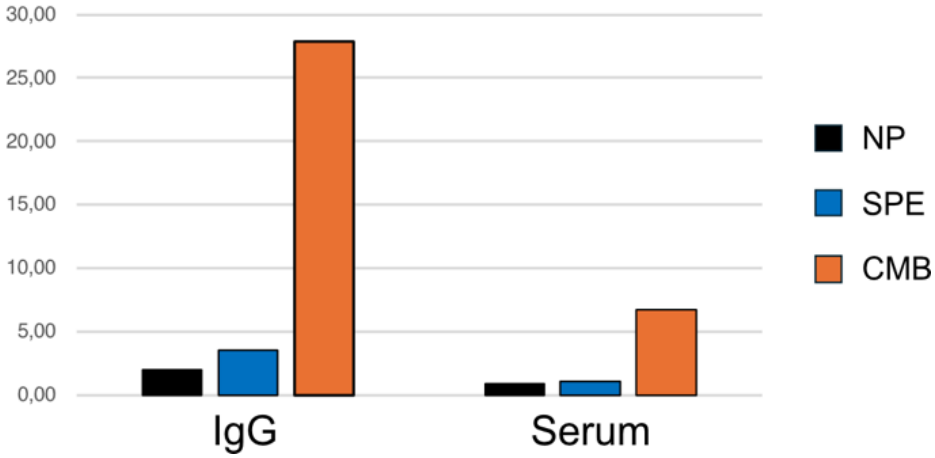
– Signal to noise values computed from total signal regions (RT 12 to 25 min.) and chromatogram regions (RT 3 to 12 min.) from FLR chromatograms of IgG and serum derived *N*-glycans (Fig. S2) without purification (NP, black), after SPE purification (SPE Blue) and after CMB purification (CMB, red). Values are expressed as Peak to Peak values (b).

